# Combined intratumoral poly(I:C) and resiquimod treatment reduces tumor growth and mitigates cancer-associated cachexia through tissue immune reprogramming

**DOI:** 10.64898/2026.12.26.776842

**Authors:** V. González-Alvarez, A. Reimúndez, A. Pensado-López, S. Caamaño, N. Seoane, J. Cañas-Martín, A. Capelo-Diz, D. Viña, C. Anfray, P. Allavena, VM. Arce, F. Torres Andón, R. Señarís

## Abstract

**Background:** Cancer-associated cachexia (CAC) is a multifactorial syndrome characterized by skeletal muscle and adipose tissue loss, partially driven by systemic inflammation. Although immunotherapy is increasingly used in cancer treatment, its influence on the development of CAC remains poorly investigated Previously, we have demonstrated that combined intratumoral stimulation of Toll-like receptors (TLR)3 and TLR7/8 using poly(I:C) and resiquimod (R848) reduces tumor growth. Here, we investigated its impact on CAC progression using appropriate preclinical murine models.

**Methods:** Lewis lung carcinoma (LLC)-bearing mice received intratumoral poly(I:C)+R848 every 3 days and were analyzed 20 days post-implantation. Tumor growth, circulating cytokines, body composition, food intake, hypothalamic markers, adipose tissue and skeletal muscle mass and morphology, and tissue immune and metabolic markers were assessed. ANCOVA was used to determine whether tissue preservation was independent of tumor burden. Selected effects were also examined in MN/MCA1 fibrosarcoma-bearing mice.

**Results:** Intratumoral poly(I:C)+R848 reduced LLC tumor growth and induced tumor immune remodeling without promoting generalized systemic inflammation. Treatment prevented the elevation in circulating IL-6 observed in untreated tumor-bearing mice and attenuated several features of CAC, including reduced food intake, adipose tissue loss, and skeletal muscle wasting. These effects were accompanied by increased hypothalamic *Agrp* expression and reduced hypothalamic inflammatory markers. Treatment also preserved adipose tissue morphology and reduced *Atgl* expression, while maintaining skeletal muscle mass and grip strength and downregulating muscle atrophy-associated genes. Immune-associated changes were detected across these peripheral tissues, including increased *Cd8* and *Ccl5* expression, suggesting potential involvement of the CCL5/CCR5 axis. Importantly, the preservation of total fat mass, gonadal white adipose tissue, and gastrocnemius muscle remained significant after adjusting for tumor burden. Consistent protective effects on adipose tissue and muscle atrophy markers were also observed in MN/MCA1-bearing mice.

**Conclusions:** Intratumoral poly(I:C)+R848 not only limits tumor growth but also attenuates CAC, preserving adipose tissue and skeletal muscle beyond the effects attributable to reduced tumor burden. These findings suggest that combined TLR3 and TLR7/8 stimulation promotes tissue-specific immune remodeling without exacerbating systemic inflammation, supporting its potential as a therapeutic strategy to simultaneously target tumor progression and cachexia.

## Introduction

Cancer-associated cachexia (CAC) affects approximately 50–80% of patients with cancer and contributes to up to 20% of cancer-related deaths [1–3].This multifactorial syndrome is characterized by involuntary weight loss, metabolic alterations, and progressive depletion of skeletal muscle and adipose tissue. CAC severely impairs physical function, quality of life, and tolerance to anticancer therapies, while effective therapeutic options remain limited [1,2].

CAC results from a complex interplay between tumor-derived factors and host responses, including systemic inflammation, metabolic and endocrine alterations, and disrupted hypothalamic signaling [3]. Beyond regulating tumor progression, the immune system may also contribute to the systemic metabolic dysfunction underlying CAC. The immune cells influence hypothalamic control of appetite and energy balance as well as the function of peripheral metabolic organs[4], though these roles remain poorly understood. Among immune populations, tumor-associated macrophages (TAMs), particularly those with an M2-like phenotype, are of particular interest because of their immunosuppressive and tumor-promoting properties and their potential contribution to cachectic processes. The accumulation and activation of M2-like macrophages in adipose tissue and skeletal muscle has been associated with enhanced lipolysis, tissue remodeling, and muscle atrophy [4–7]. T lymphocytes may similarly contribute to metabolic tissue remodeling, yet their role in CAC remains largely unexplored [4,8,9].

Understanding immune regulation in CAC is particularly relevant in the context of cancer immunotherapy. In particular, Toll-like receptor (TLR) agonists can activate innate immunity to drive antitumor responses [10–12]. Consistent with this rationale, we have recently demonstrated that combined administration of poly(I:C) (TLR3 agonist) and resiquimod (R848, TLR7/8 agonist), through either intratumoral or intravenous routes, elicits potent antitumor immunity, promoting macrophage and T cell tumor infiltration, reprogramming TAMs toward a pro-inflammatory phenotype, resulting in tumor reduction, and systemic antitumoral immune memory [13,14]. However, whether this immune-mediated tumor control also influences the systemic metabolic alterations associated with CAC remains unknown.

Building on our previous findings [13], the present study used the Lewis lung carcinoma (LLC)-bearing mouse, which displays a more pronounced cachectic phenotype than the CMT167 model investigated in our previous work, to assess the effects of intratumoral poly(I:C)+R848 on cachexia-associated alterations, and immune remodeling across multiple tissues, including the tumor, hypothalamus, adipose tissue, and skeletal muscle. Selected findings were further validated in the MN/MCA1 fibrosarcoma mouse model.

## Materials and Methods

### Animals and Treatments

Animal experiments were approved by the Animal Care Ethics Committee of the University of Santiago de Compostela and Humanitas University and conducted in accordance with EU Directive 2010/63/EU and ARRIVE 2.0 guidelines [15].

For CAC induction, male C57BL/6 mice (10-12 weeks) received an injection of 0.50 x 10^6^ LLC cells in the right thigh. Tumor growth was monitored using a digital caliper and volume calculated as (width^2^ x length)/2. Once tumors became palpable (day 6), tumor-bearing mice were randomized to two experimental groups: (a) LLC mice treated with vehicle (LLC); (b) LLC pIC+R848, mice treated with intratumoral injections of poly(I:C) HMW (25 µg, #tlr-pic, InvivoGen) combined with resiquimod (25 µg, #tlr-R837, InvivoGen) every 3 days, as previously described [13]. Sham mice received vehicle injections.

Key findings were validated in female C57BL/6 mice bearing MN/MCA1 fibrosarcoma cells. In this model, 1 × 10^5^ MN/MCA1 cells were injected intramuscularly (caudal thigh muscle) at Humanitas University (Milan, Italy).

### Body Weight (BW), composition, food intake and grip strength

BW was recorded every 2 days. Lean and fat mass were measured using EchoMRI before cancer cell implantation and at the experimental endpoint. Tumor mass was subtracted to calculate tumor-free BW and lean mass. Food intake represents the mean consumption on days 18 and 19 post-tumor-implantation and was determined manually by weighing food pellets daily. Forelimb grip strength was assessed using a grip strength meter.

### Sample Collection

Mice were euthanized on day 20 by isoflurane overdose followed by cervical dislocation. Blood was collected by retro-orbital puncture for serum isolation. Hypothalamus, gastrocnemius and tibialis anterior muscle (non-tumor-bearing leg), gonadal and subcutaneous WAT, and tumors were dissected, weighed, and frozen or formaldehyde-fixed for molecular and histological analyses.

### Serum Analysis

Serum IFN-γ, IL-10, IL-4, CCL5, and CXCL10 levels were measured using a MILLIPLEX MAP Mouse Cytokine/Chemokine Magnetic Bead Panel (MCYTOMAG-70K; Millipore), while IL-6, TNF-α, and leptin were assessed using commercial ELISA kits (M6000B and MOB00, R&D Systems; BMS607-3, Thermo Fisher Scientific), following the manufacturers’ instructions.

### RT-qPCR

Total RNA was extracted from frozen tissues using TRIzol, reverse-transcribed with M-MLV reverse transcriptase and analyzed by qPCR using Luminaris color HiGreen Master Mix on a QuantStudio 7 Flex Real-Time PCR System (primers listed in **Table S1**). Relative gene expression was calculated using the 2^−ΔΔCt^ method and normalized to GAPDH or HPRT.

### Western Blot Analysis

Frozen tissues were homogenized in RIPA buffer (30 Hz, 3 min) using a Tissue Lyser II (Qiagen) and centrifuged (7260 *g*, 15 min, 4 °C). Equal protein amounts were separated by SDS-PAGE, transferred to PVDF membranes, blocked with 5% BSA, and incubated with primary antibodies overnight at 4 °C (**Table S2**), followed by 1-hour incubation with HRP-conjugated secondary antibodies and ECL detection. Protein levels were normalized to GAPDH (muscle), vinculin (WAT), or the corresponding total protein (for phosphorylated targets).

### Histology

Paraffin-embedded samples were deparaffinized, rehydrated, and H&E-stained following standard protocols. Images (3-4 random fields/sample) were acquired using an Olympus IX73 microscope. Adipocyte area was quantified in 100 cells/ animal using ImageJ.

### Sample size and Statistical Analysis

Sample size (*n*= 10 animals/group) was determined *a priori* using G*Power (version 3.1), based on previous LLC model data (one-way ANOVA, α = 0.05, power = 80%). Data are expressed as mean ± SEM. Mice were randomly assigned to groups, and selected assessments were blinded. Statistical analyses were performed using GraphPad Prism 10. Unpaired two-tailed Student’s *t*-tests, one-way ANOVA with Tukey’s post hoc test, and two-way repeated-measures ANOVA with Sidak’s post hoc test were used, as appropriate. ANCOVA was performed to compare regression slopes and elevations relating fat and skeletal tissue mass to tumor mass between untreated and pIC+R848-treated LLC-bearing mice. Statistical significance was set at *p* < 0.05.

Further details are provided in Supplementary Methods.

## Results

### 1. Poly(I:C)+R848 treatment restrains LLC tumor growth through tumor microenvironment immune reprogramming without sustained systemic inflammation

LLC-bearing mice received intratumoral injections of poly(I:C)+R848 every three days, following the regimen described by our research group [13] (Fig. 1A). Treatment significantly reduced both tumor volume and weight compared with vehicle-treated LLC mice (Fig. 1B, C). This antitumor activity was accompanied by increased intratumoral expression of *Prf1* (perforin)*, Gzmb* (granzyme B), *Cd4, and Cd8*, *Adgre1*(F4/80), *Nos2* (iNOS)*, Ccl5* and *Cxcl10*, alongside reduced expression of the M2-associated markers *Arg1* and *Mrc1*(CD206). Tumor *Il6* expression was also increased (Fig. 1D) These findings indicate enhanced cytotoxic immune infiltration and macrophage reprogramming toward a pro-inflammatory phenotype, as described in our previous study [13].

**Figure 1:**
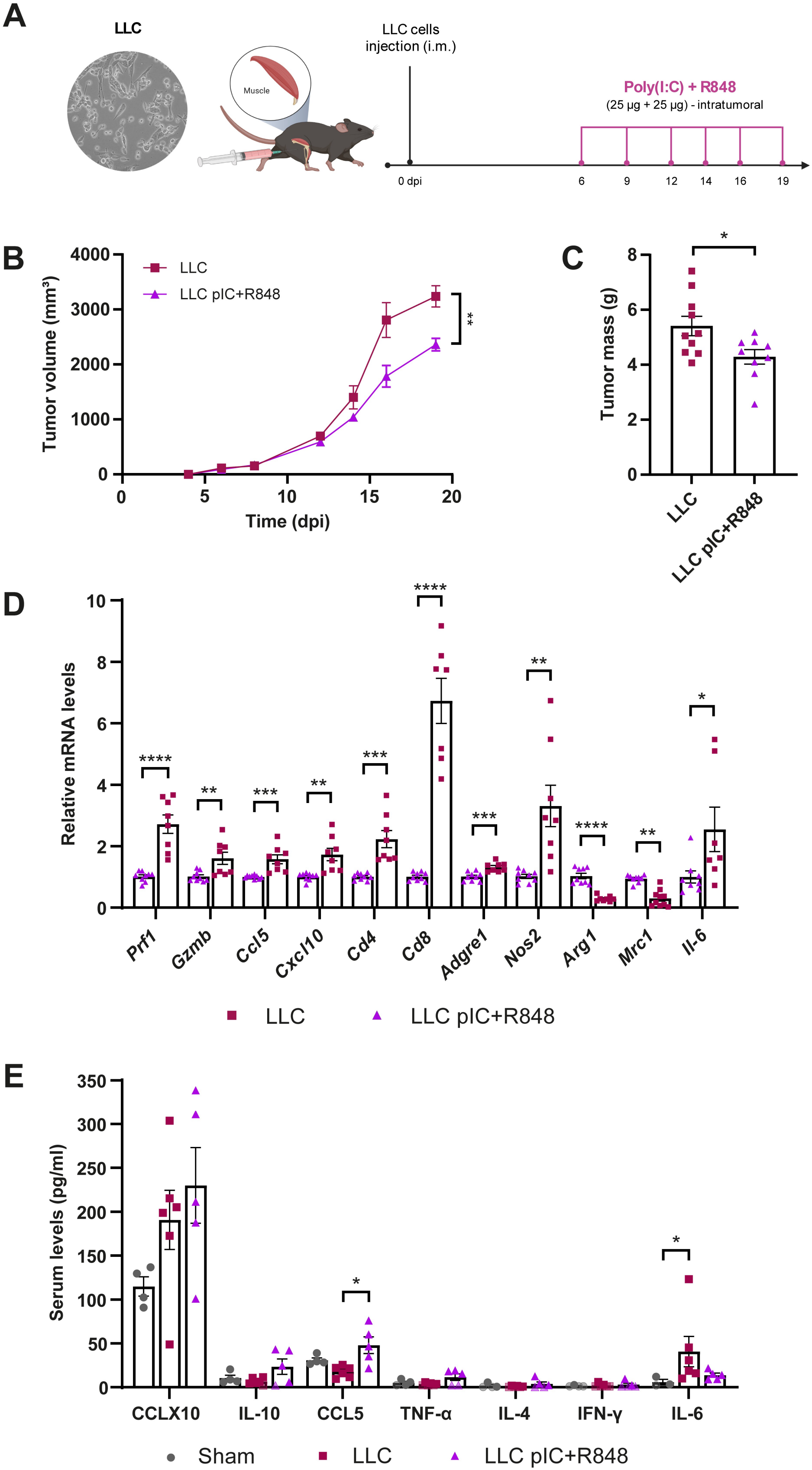
Intratumoral poly(I:C)+R848 treatment reduces LLC tumor growth and induces tumor immune remodeling without sustained systemic inflammation. LLC-bearing mice received intratumoral injections of poly(I:C)+R848 (pIC+R848) every 3 days starting on day 6 post-tumor cell injection (dpi) and were euthanized on day 20 (experimental endpoint), as depicted in the experimental scheme (A). (B, C) Tumor volume over time, monitored using a caliper, and tumor mass measured after dissection at necropsy. *n*= 10 mice per group. (D) Relative tumor mRNA expression of *Prf1* (perforin)*, Gzmb* (granzyme B), *Cd4, and Cd8*, *Adgre1*(F4/80), *Nos2* (iNOS)*, Ccl5* and *Cxcl10*, *Arg1* (*arginase 1*) and *Mrc1*(CD206)*, and Il6,* determined by RT-qPCR. *n*= 7-10 mice per group. (E) Serum levels of CXCL10, IL-10, CCL5, TNF-α, IL-4, IFN-γ and IL-6, measured by ELISA or multiplex assays. *n*= 4-5 mice per group. Data are presented as mean ± SEM. Tumor volume over time was analyzed using two-way repeated-measures (RM) ANOVA with time and treatment as factors, followed by Sidak’s post-hoc test. All other comparisons were analyzed using an unpaired two-tailed Student’s *t* test. \**p* < 0.05, \*\**p* < 0.01, \*\*\**p* < 0.001, \*\*\*\**p* < 0.0001.

Despite this local immune activation, treatment did not increase circulating levels of TNFα, IFNγ, IL-4, IL-10 or CXCL10. Notably, it prevented the rise in circulating IL-6 observed in untreated LLC-bearing mice (Fig. 1E). CCL5 was the only cytokine analyzed that was significantly elevated in treated versus untreated tumor-bearing mice. Thus, intratumoral poly(I:C)+R848 induces a robust intratumoral antitumor immune response without promoting sustained systemic inflammation at the experimental endpoint, maintaining a circulating profile compatible with regulated immune activation.

### 2. Poly(I:C)+R848 treatment attenuates cancer-associated cachexia and modulates hypothalamic immune homeostasis

LLC-bearing mice developed cachexia, characterized by reduced body weight, lean and fat mass and food intake (Fig. 2A-D). Intratumoral poly(I:C)+R848 partially attenuated this wasting phenotype, significantly preserving fat mass and restoring food intake, while inducing a positive, albeit non-significant, trends in total body weight and lean mass (Fig. 2A-D).

**Figure 2:**
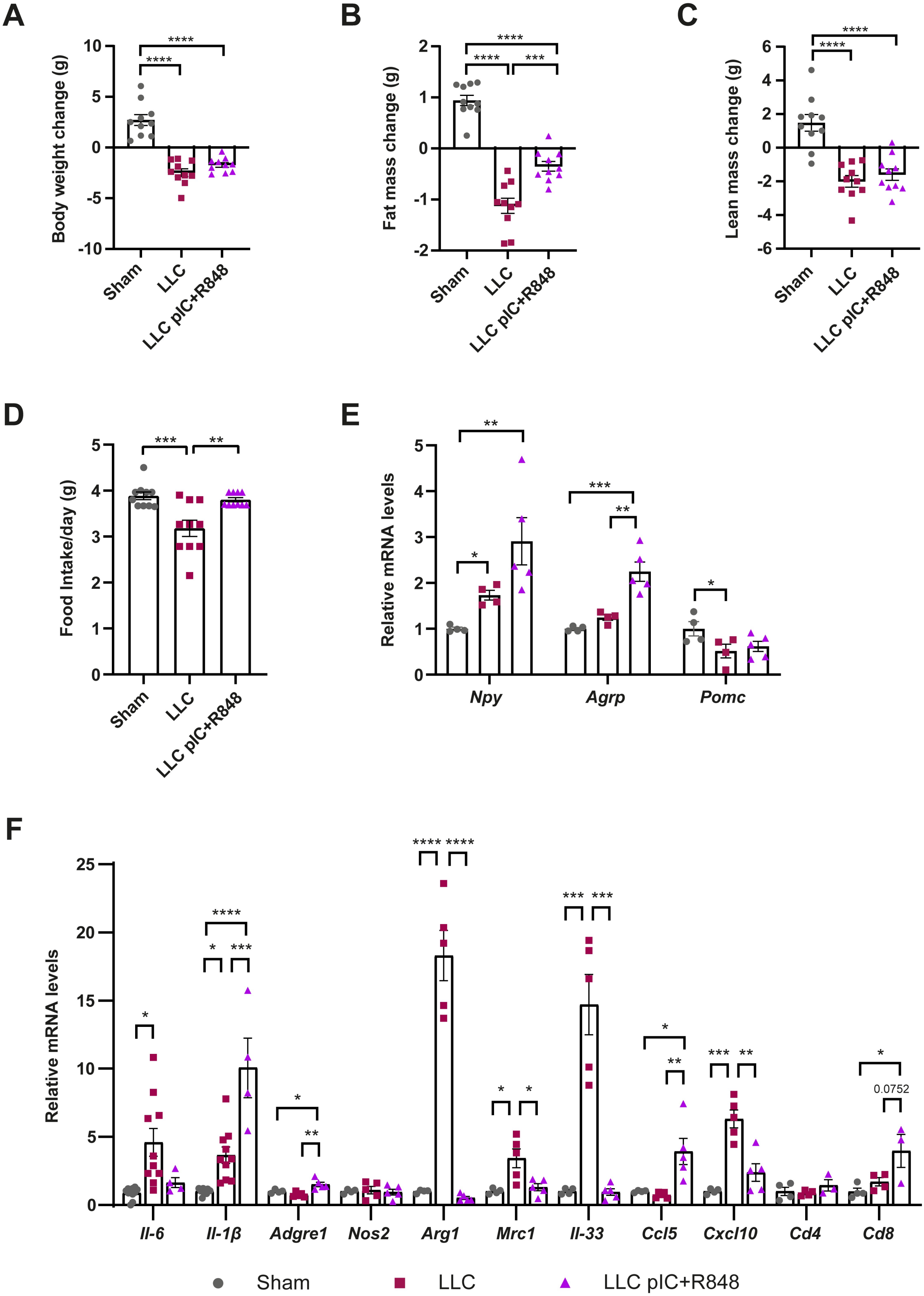
Intratumoral poly(I:C)+R848 attenuates cancer-associated cachexia and restore food intake. Results are shown for Sham, LLC and LLC-treated with poly(I:C)+R848 (pIC+R848) at the experimental endpoint. Changes from baseline in **(A)** body weight, **(B)** fat mass and **(C)** lean mass are shown. Body weight and lean mass were calculated after subtracting tumor mass from final values. Body composition was assessed by EchoMRI. *n*= 10 mice per group**. (D)** Daily food intake, averaged across days 18 and 19 post-tumor cell injection (dpi). *n*= 10 mice per group. **(E)** Relative hypothalamic mRNA levels of *Npy, Agrp*, and *Pomc* quantified by RT-qPCR. *n*= 4-5 mice per group. **(F)** Relative hypothalamic mRNA expression of *Il6, Il1β, Adgre1, Nos2, Arg1, Mrc1, Il33, Ccl5, Cxcl10, Cd4, Cd8,* determined by RT-qPCR. *n*= 3-10 mice per group. Data are presented as mean ± SEM. Statistical comparisons were performed using one-way ANOVA followed by Tukey’s post-hoc test. \**p* < 0.05, \*\**p* < 0.01, \*\*\**p* < 0.001, \*\*\*\**p* < 0.0001.

Hypothalamic gene expression analysis revealed an altered neuropeptide expression profile in untreated LLC mice, characterized by elevated *Npy* and reduced *Pomc* expression despite persistent hypophagia [16] (Fig. 2E). Poly(I:C)+R848 treatment significantly upregulated *Agrp* expression (Fig. 2E), in parallel with the restoration of food intake (Fig. 2D).

In addition, LLC-bearing mice exhibited hypothalamic inflammatory changes, with increased *Il6* and *Il1β* expression, accompanied by elevated *Arg1*, *Mrc1, Il33* and *Cxcl10* mRNA levels (Fig. 2F). Notably, treatment prevented the tumor-associated increase of *Il6*, and reduced A*rg1*, *Mrc1*, I*l33*, and C*xcl10* expression, while increasing C*cl5, Cd8* and *Adgre1* (Fig. 2F). In contrast, *Il1β* remained elevated, and N*os2* and *Cd4* mRNA levels were unchanged. These data indicate that intratumoral immunotherapy drives a partial remodeling of the hypothalamic immune microenvironment associated with improved food intake.

### 3. Poly(I:C)+R848 treatment preserves adipose tissue and promotes local immune remodeling

LLC-bearing mice exhibited significant reductions in gonadal and subcutaneous white adipose tissue (gWAT and scWAT) mass, accompanied by decreased circulating leptin levels (Fig. 3A-C). Intratumoral poly(I:C)+R848 significantly attenuated fat loss in both depots and restored circulating leptin (Fig. 3A-C). Histological analysis confirmed preservation of adipocyte size and tissue architecture, together with reduced gWAT *Atgl* expression, whereas *Hsl* mRNA levels remained unchanged (Fig. 3D-G). Importantly, ANCOVA using tumor mass as a covariate demonstrated that differences in total fat mass and gWAT mass between treated and untreated LLC-bearing mice remained statistically significant after adjusting for tumor burden (Fig. 3H, I)

**Figure 3:**
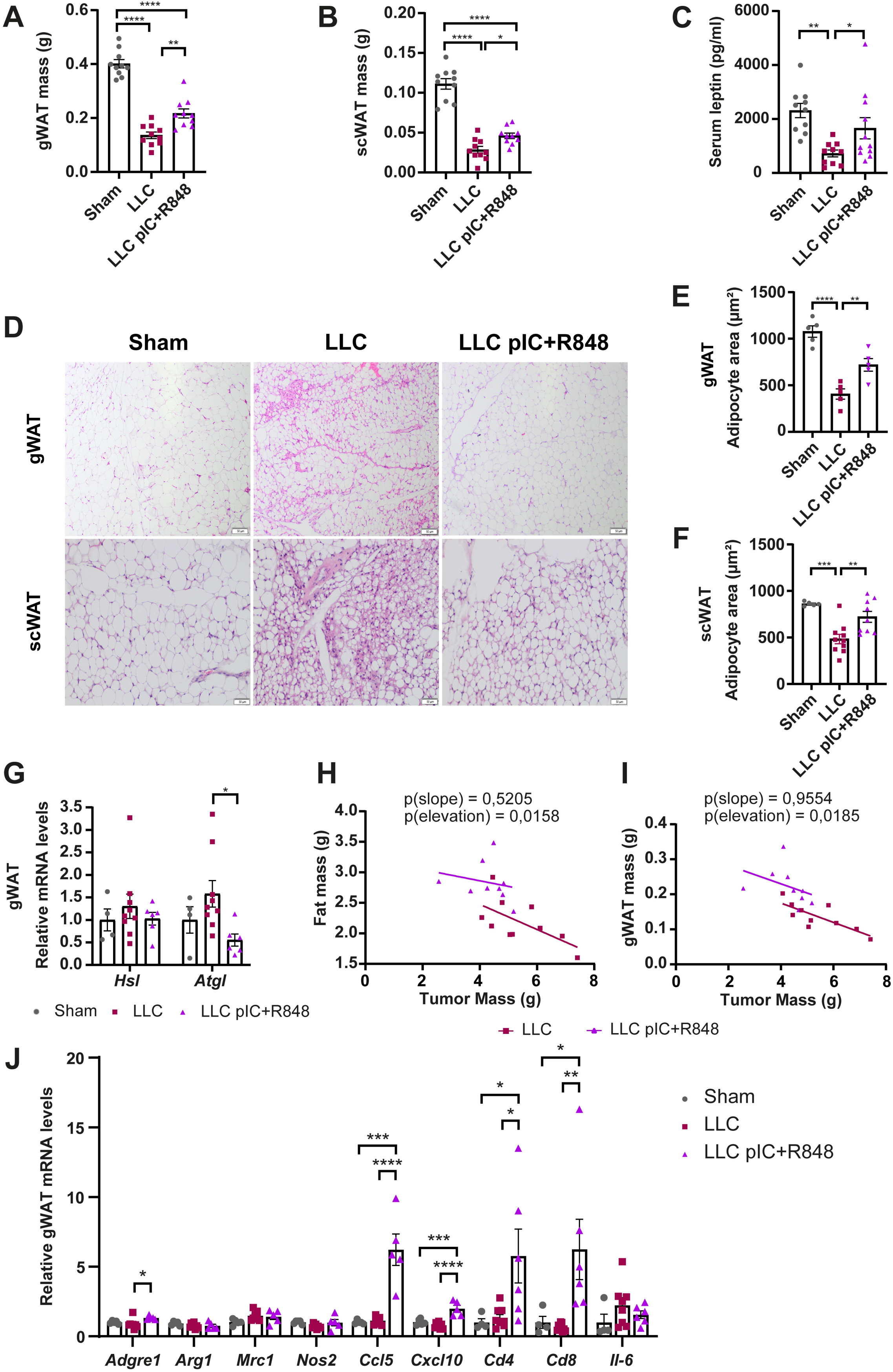
Intratumoral poly(I:C)+R848 preserves white adipose tissue mass in LLC-bearing mice. Data from Sham, LLC, and poly(I:C)+ R848-LLC-treated (pIC+R848) are shown at the experimental endpoint. **(A)** Gonadal (g), **(B)** subcutaneous (sc) WAT mass and **(C)** serum leptin levels. **(D)** Representative images of gWAT and scWAT sections stained with hematoxylin and eosin (H&E). **(E and F)** Quantification of adipocyte area in H&E-stained sections. **(G)** Relative mRNA levels of *Hsl* and *Atgl* in gWAT, assessed by RT-qPCR. **(H)** Relationship between tumor mass (measured after dissection at necropsy) and total fat mass (determined by EchoMRI at the experimental endpoint). **(I)** Association between tumor mass and total gWAT mass, determined by dissection at necropsy. For panels H and I, ANCOVA was performed using tumor mass as a covariate. Data are presented as regression lines with individual values. Regression slopes and elevations were compared between experimental groups. **(J)** Relative mRNA levels of *Adgre1, Arg1, Mrc1, Nos2, Ccl5*, and *Cxcl10*, *Cd4*, *Cd8* and *Il6* were determined by RT-qPCR in gWAT. Results are shown as mean ± SEM. *n* = 10 (A-C), 5 (E), 5-10 (F), 4-9 (G), 9-10 (H-I), 5-8 (J) mice per group. Differences between groups were analyzed using one-way ANOVA, followed by Tukey’s test. For ANCOVA p-values for differences in slopes and elevations are reported. \**p* < 0.05, \*\**p* < 0.01, \*\*\**p* < 0.001, \*\*\*\**p* < 0.0001.

Regarding local immune responses, although LLC alone induced minimal changes in gWAT immune markers, poly(I:C)+R848 upregulated *Adgre1*, *Ccl5*, *Cxcl10, Cd4 and Cd8* mRNA levels without significantly altering *Nos2*, *Arg1*, *Mrc1* or *Il6* expression (Fig. 3J). Thus, adipose tissue preservation was accompanied by adipose tissue immune remodeling rather than broad inflammatory activation.

### 4. Poly(I:C)+R848 treatment attenuates skeletal muscle loss and improves muscle function

Untreated LLC-bearing mice exhibited reduced forelimb grip strength and gastrocnemius mass, with increased expression of the muscle atrophy markers *MuRF1* and *atrogin-1* (Fig. 4A-F). Intratumoral poly(I:C)+R848 preserved muscle strength and partially attenuated muscle loss, reducing the expression of both atrophy markers (Fig. 4A-F). However, treatment did not significantly reduced muscle *Il6* expression or the elevated pSTAT3 levels observed in untreated LLC mice (Fig. 4D, E, G). Interestingly, ANCOVA using tumor mass as a covariate confirmed that gastrocnemius mass remained significantly higher in treated mice after adjusting for tumor burden (Fig. 4C).

**Figure 4:**
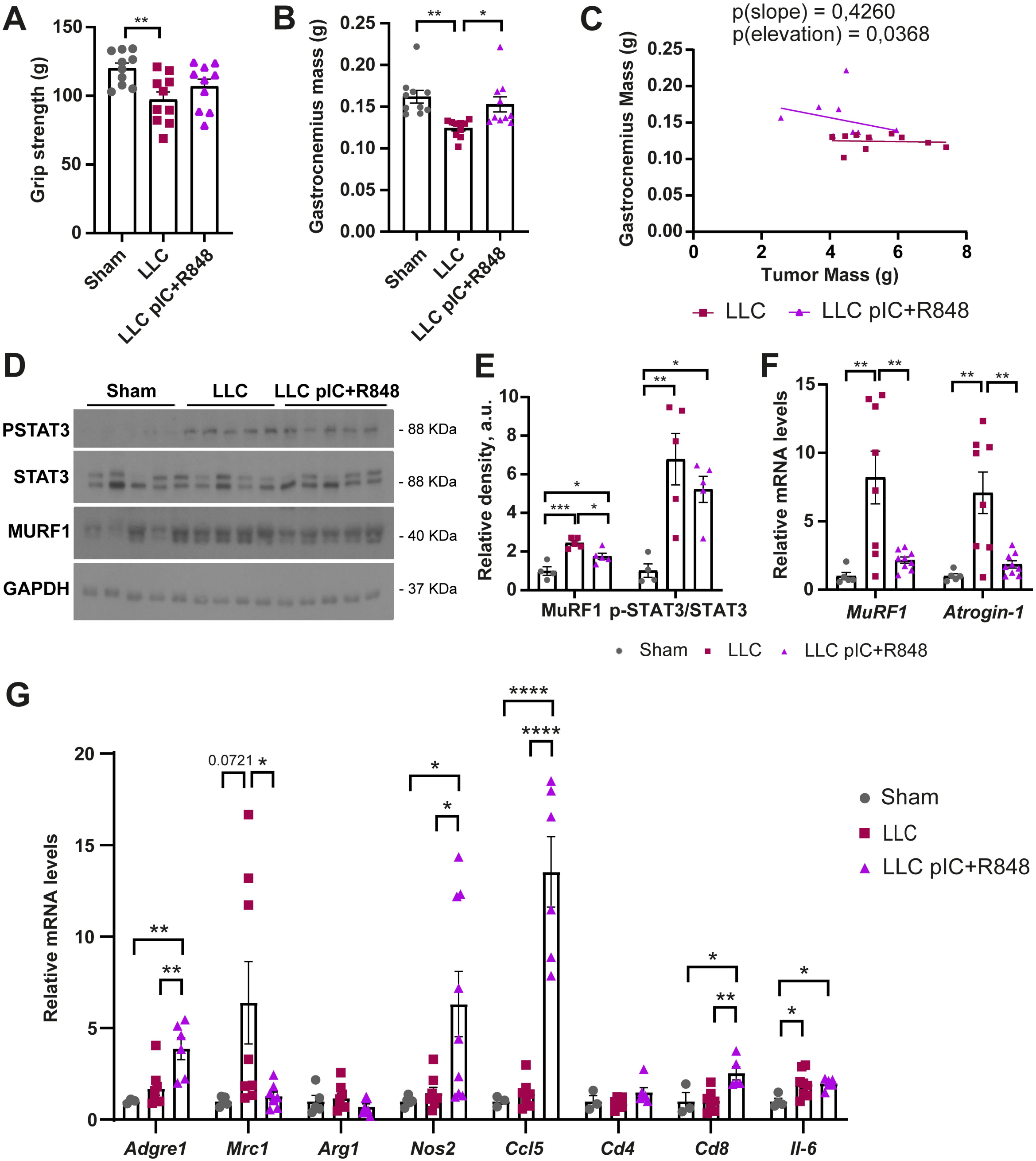
Intratumoral poly(I:C)+R848 preserves skeletal muscle mass and function and attenuates muscle wasting in LLC-induced cachexia. LLC-bearing mice were treated with intratumoral poly(I:C)+R848 (pIC+R848) according to the experimental protocol, and skeletal muscle parameters were assessed at the experimental endpoint. **(A)** Forelimb grip strength. The results of five trials per mouse were averaged. **(B)** gastrocnemius muscle mass and **(C)** Association between tumor mass and gastrocnemius muscle mass, as determined by dissection at necropsy. Data are presented as regression lines with individual values. Regression slopes and line elevation were compared between experimental groups. **(D)** Representative Western blot images and **(E)** quantification of MuRF1 and phosphorylated STAT3 (pSTAT3) and total STAT3 levels in gastrocnemius muscle. **(F)** Relative mRNA expression levels of *MuRF1*, and *Atrogin-1* in gastrocnemius muscle assessed by RT-qPCR. **(G)** Relative mRNA expression levels of *Adgre1*, *Mrc1, Nos2, Arg1, Ccl5, Cd4, Cd8* and *Il6* in gastrocnemius muscle determined by RT-qPCR. Data are presented as mean ± SEM. *n* = 10 (A), 10 (B), 9 (C), 4-8 (D-G)). Differences between groups were analyzed using one-way ANOVA, followed by Tukey’s test. For ANCOVA p-values for differences in slopes and elevations are indicated. \**p* < 0.05, \*\**p* < 0.01, \*\*\**p* < 0.001, \*\*\*\**p* < 0.0001.

Regarding immune markers, treatment decreased muscle *Mrc1* expression while increasing *Adgre1, Nos2, Ccl5* and *Cd8* mRNA levels (Fig. 4G), indicating local immune remodeling associated with the preservation of muscle mass and function.

### 5. Protective effects of poly(I:C)+R848 treatment are reproduced in a second tumor model

To validate selected findings, we investigated intratumoral poly(I:C)+R848 in MN/MCA1 fibrosarcoma-bearing mice. Treatment reduced tumor volume and prevented the increase in MuRF1 and atrogin-1 protein levels in the tibialis anterior muscle. In parallel, it reduced gWAT ATGL protein levels and partially restored adipocyte size (Suppl. Fig. 1). Together, these findings demonstrate that the muscle- and adipose-protective effects of poly(I:C)+R848 treatment are reproducible across distinct tumor models.

## Discussion

Cancer-associated cachexia (CAC) is a multifactorial syndrome characterized by progressive muscle and adipose tissue wasting, anorexia and systemic metabolic dysfunction. Despite its clinical impact, effective therapeutic options remain limited [1,2,4]. Our study demonstrates that intratumoral administration of the TLR3/TLR7-8 agonist combination, poly(I:C)+R848, not only inhibits LLC tumor growth but also attenuates several manifestations of CAC, suggesting that tumor-directed immune modulation may influence systemic metabolic homeostasis.

Combined TLR3/TLR7-8 stimulation activates complementary TRIF- and MyD88-dependent pathways, promoting innate and adaptive antitumor immunity alongside macrophage reprogramming [11,12]. Consistent with our previous reports [13,14], intratumoral poly(I:C)+R848 induced extensive immune reprogramming within the LLC tumor microenvironment, characterized by elevated expression of cytotoxic lymphocyte markers and chemokines (*Cd8, Cd4, Gzmb, Prf1, Ccl5 and Cxcl10*), increased *Nos2*, and reduced M2-associated markers (Arg1 and *Mrc1*).

Despite this intratumoral immune activation, treatment did not trigger sustained systemic cytokine elevation at the experimental endpoint (20 days after tumor implantation), aligning with our earlier observations following both intratumoral and intravenous administration [13,14]. Notably, intratumoral *IL6* expression increased whereas circulating IL-6 elevation was prevented, underscoring a dissociation between local and systemic inflammatory responses.

Previous evidence supporting a therapeutic role for TLR agonists in CAC is limited. One study reported that resiquimod (R848) monotherapy improved skeletal muscle-related cachexia parameters in tumor-bearing mice without preventing adipose tissue wasting [17]. Because combined poly(I:C)+R848 therapy has shown superior antitumor efficacy compared with R848 alone [13], investigating its effects on CAC was particularly relevant.

The major finding of the present study was the attenuation of CAC, encompassing restored food intake and the preservation of both adipose and skeletal muscle mass. Crucially, these protective effects were not fully accounted for by reduced tumor burden, as tissue mass preservation remained statistically significant after adjusting for tumor mass.

In the central nervous system, the hypothalamus exhibited substantial immune remodeling, characterized by reduced expression of *Il6, Arg1, Mrc1, Il33* and *Cxcl10*, alongside increased *Agrp* expression and improved food intake. *Il1β* remained elevated, suggesting that partial restoration of hypothalamic immune homeostasis may accompany the recovery of feeding behavior.

Adipose tissue exhibited particularly marked protection, evidenced by the preservation of both WAT depots, improved adipocyte morphology, reduced *Atgl* expression, and restored circulating leptin levels. Concurrently, treated mice showed increased adipose expression of *Adgre1, Ccl5, Cxcl10, Cd4* and *Cd8*, without a clear macrophage polarization signature or broad inflammatory activation. Emerging evidence indicates that tissue-resident T cells and macrophages may contribute to adipose tissue homeostasis and lipid handling [18–20]. Thus, the immune signature observed after treatment in WAT may reflect adaptive tissue reorganization rather than pathogenic inflammation, although the exact cellular subsets involved remain to be defined.

Similarly, poly(I:C)+R848 preserved skeletal muscle mass and strength while reducing MuRF1 and atrogin-1 levels. These protective effects occurred alongside increased muscle *Adgre1, Nos2, Ccl5* and *Cd8* expression and reduced *Mrc1* expression. Notably, muscle *Il6 mRNA* and pSTAT3 protein levels remained elevated, suggesting that muscle preservation was not necessarily associated with normalization of the IL-6/STAT3 axis. The observed immune changes may contribute to a more favorable environment for muscle maintenance, particularly given the reported involvement of T lymphocytes and macrophages in muscle homeostasis and regeneration [7–9].

An important unresolved question is how local tumor immunomodulation propagates protective signals to distant metabolic tissues. The consistent upregulation of *Ccl5* and *Cd8* expression across the tumor, hypothalamus, adipose tissue and skeletal muscle, paired with elevated circulating CCL5 levels, highlights the CCL5/CD8+ T cell axis as potential mediators of tumor-host communication. While we had demonstrated that CD4+ and CD8+ T-cell depletion abolishes the antitumor efficacy of poly(I:C)+R848 [13], whether these lymphocyte populations are similarly required for the systemic metabolic benefits observed here remains to be determined.

A key limitation of this study is that tissue immune profiles were assessed primarily via mRNA analysis, preventing the identification of cellular sources, spatial localization and functional activation states. Furthermore, elevated chemokine transcripts do not directly confirm immune cell recruitment. Future studies using complementary techniques will be required to establish the underlying cellular mechanisms and determine the specific contribution of CCL5/CCR5 signaling. Longitudinal analyses will also be needed to resolve the temporal sequence linking local immune remodeling and cachexia prevention.

Overall, our findings demonstrate that intratumoral poly(I:C)+R848 combines antitumor activity with prevention of CAC, preserving adipose tissue, skeletal muscle and food intake. These benefits extend beyond tumor burden reduction alone and are associated with coordinated, tissue-specific immune remodeling in the absence of sustained systemic inflammation. This study identifies a potential link between tumor-directed immunotherapy and systemic metabolic homeostasis, providing a basis for targeting immune-metabolic crosstalk in cancer cachexia.

## Acknowledgments

The authors gratefully acknowledge the excellent technical assistance of Luz Casas and Juan Silva (Dep. Physiology. CIMUS. USC) and Jose Manuel Brea (Dep. Pharmacology. CIMUS. USC).

## Author contributions

RS and FTA: conceptualization. VGA, SC, JCM, ACD, NS, APL, AR, CA: performed research. RS, FTA, VMA, CA, PA, DV, AR: supervision and analysis of data. RS and VGA: wrote original draft. VGA, AR, APL, DV, CA, PA, VMA, FTA, and RS: reviewed and edited manuscript. RS.: funding acquisition and project administration. All authors contributed to the article and approved the submitted version.

---

**Suppl. Fig.1:**
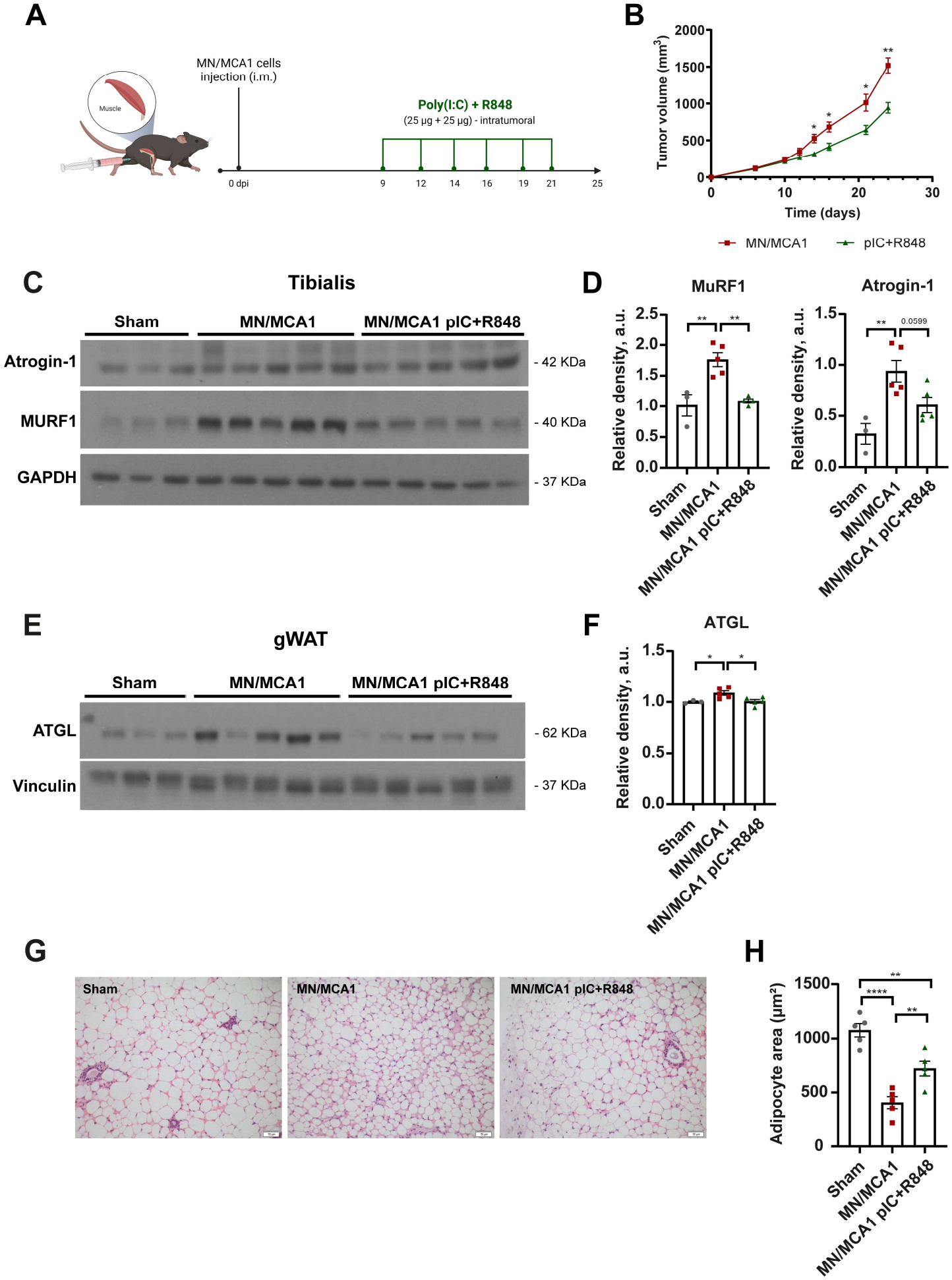
Intratumoral poly(I:C)+R848 treatment attenuates cachexia-associated molecular alterations in the MN/MCA1 fibrosarcoma model. **(A)** Female mice bearing intramuscular MN/MCA1 fibrosarcoma tumors received six intratumoral injections of poly(I:C)+R848 (pIC+R848) between days 9 and 21 post-tumor cell injection and were euthanized on day 25 (experimental endpoint), as illustrated in the experimental scheme. **(B** Tumor volume over time, monitored using a caliper. **(C and D)** Representative Western blot images and quantification of MuRF1 and Atrogin-1 protein levels in anterior tibialis muscle. **(E and F)** Representative Western blot images and quantification of ATGL protein level in gonadal WAT. **(G and H)** Representative images of gWAT sections stained with hematoxylin and eosin and quantification of adipocyte area. Data are presented as mean ± SEM. *n*= 3-5 mice per group. Differences between groups were analyzed using one-way ANOVA, followed by Tukey’s test. \**p* < 0.05, \*\**p* < 0.01.

**Table S1:**
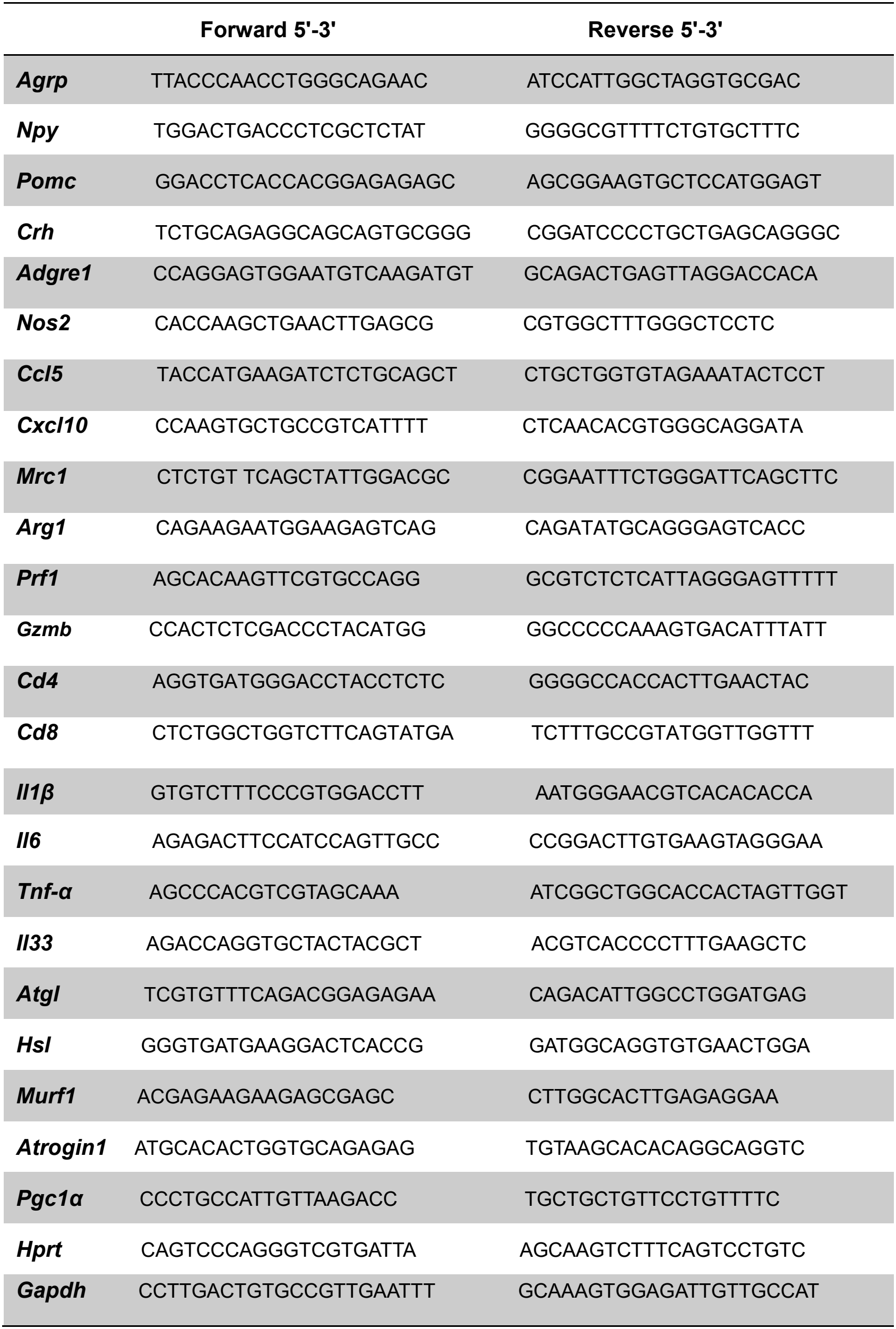
List of primers used in qPCR.

**Table S2:** List of antibodies used in the present study.

| **ANTIBODIES** | **SOURCE** | **DILUTION** | **IDENTIFIER** |
|---|---|---|---|
| **STAT3** | Mouse monoclonal | 1:250 | ab50761 abcam |
| **phospho-STAT3(Tyr705) (D3A7)** | Rabbit monoclonal | 1:1000 | #9145 Cell Signaling |
| **MuRF1 (C-11)** | Mouse monoclonal | 1:500 | sc-398608 Santa Cruz |
| **Atrogin-1 (F-9)** | Mouse monoclonal | 1:500 | Sc-166806 Santa Cruz |
| **ATGL** | Rabbit polyclonal | 1:1000 | #2138 Cell Signaling |
| **Vinculina** | Mouse monoclonal | 1:2000 | V5405 Sigma Aldrich |
| **GAPDH (0411)** | Mouse monoclonal | 1:10000 | sc-47724 Santa Cruz |
| **Anti-mouse IgG, HRP-linked antibody** | Horse Polyclonal | 1:5000 | #7076 Cell Signaling |
| **Anti-rabbit IgG, HRP-linked antibody** | Goat polyclonal | 1:5000 | #7074 Cell Signaling |

