## Supplementary methods for "Combined intratumoral poly(I:C) and resiquimod treatment reduces tumor growth and mitigates cancer-associated cachexia through tissue immune reprogramming"

### Supplementary material and methods

#### Cell culture

Lewis lung carcinoma (LLC) cells were kindly provided by the research group of Prof. R. Zechner and Dr. M. Schweiger (Institute of Molecular Biosciences, University of Graz, Austria) and were originally purchased from ATCC (Cat# CRL-1642). Cells were grown in high-glucose (25 mM) Dulbecco’s modified Eagle’s medium (DMEM, Biowest) supplemented with 10% (v/v) fetal bovine serum (FBS, Gibco), 1% (v/v) penicillin–streptomycin (Gibco), and 2 mM L-glutamine (Gibco). Cells were maintained at 37°C in a humidified atmosphere containing 5% $CO_2$ and were routinely tested and confirmed to be free of mycoplasma contamination.

#### Animals and Treatments

Animal experiments were conducted at the Centro de Biomedicina Experimental de Galicia (CEBEGA) under procedures 15012/2021/004 and 15012/2021/007, approved by the Animal Care Ethics Committee of the University of Santiago de Compostela in accordance with European Directive 2010/63/EU. Male C57BL/6 mice (10–12 weeks of age) were housed under controlled environmental conditions (22 ± 2 °C, 12-hour light/dark cycle) with *ad libitum* access to chow and water.

To induce cancer cachexia, mice were injected intramuscularly into the right thigh with $0.50 \times 10^6$ Lewis lung carcinoma (LLC) cells, suspended in 50 µL of PBS, whereas Sham control mice received an equal volume of PBS. Tumor growth was monitored using a digital caliper, and tumor volume was calculated using the formula: tumor volume = $(\text{width}^2 \times \text{length})/2$. Once tumors became palpable (day 6), tumor-bearing mice were randomly assigned to the following experimental groups: (a) LLC mice treated with vehicle only (LLC, *n*=10); (b) LLC pIC+R848 (*n*=10), mice treated with an intratumoral injection of the combination of poly(I:C) HMW (TLR 3 agonist) (25 µg, #tlr-pic, InvivoGen) and resiquimod (TLR 7/8 agonist) (25 µg, #tlr-R837, InvivoGen) every 3 days, following the protocol established by our research group [1]. Mice in the Sham group (*n*=10) received the corresponding treatment vehicles.

An additional mouse model of cachexia was used to validate findings. Female C57BL/6 mice bearing MN/MCA1 fibrosarcoma tumors were used at Humanitas University, Milano, Italy, under procedure: 453/2020-PR, 6B2B3.103. In this model, $1 \times 10^5$ MN/MCA1 cells were injected into the caudal thigh muscle. MN/MCA1 is a fibrosarcoma line established in house via subcutaneous inoculation of 3-methylcolantrene [2].

Mice were anesthetized with isofluorane using a closed-circuit system during tumor implantation and intratumoral injections. For all other procedures, animals were manually restrained. LLC-bearing mice were euthanized on day 20 post-inoculation based on established laboratory protocols indicating that animals reach predefined humane endpoints at this stage, including a maximum tumor diameter of 20 mm, onset of tumor ulceration, signs of pain, or impairment of basic functions such as walking.

#### Body Weight, composition, food intake and sample collection

Body weight was recorded every 2 days. Lean and fat mass were measured using EchoMRI before cancer cell implantation and at endpoint. Tumor mass was subtracted to calculate tumor-free body weight and lean mass. Food intake was assessed by manually weighing food pellets daily for 24 hours.

Mice were euthanized 20 days after cancer cell implantation with isoflurane overdose followed by cervical dislocation. Blood was collected by retroorbital puncture, centrifuged (2000 *g*, 10 min, 4 °C), and serum stored at −80 °C. Tissues collected and weighed included hypothalamus, gastrocnemius and anterior tibialis from the non-tumor-bearing leg, gonadal and subcutaneous WAT, and tumor. Tissues were then either frozen or fixed in formaldehyde for subsequent molecular and histological analysis.

#### Grip Strength

Forelimb grip strength was assessed using a grip strength meter. The results of five trials per mouse were averaged.

#### Serum Analysis

Serum levels of IFN-γ, IL-10, IL-4, CCL5, and CXCL10 were measured using the MILLIPLEX MAP Mouse Cytokine/Chemokine Magnetic Bead Panel (MCYTOMAG-70K; Millipore). Serum IL-6, TNF-α and leptin concentrations were determined using commercially available ELISA kits: Mouse IL-6 Quantikine ELISA (M6000B; R&D Systems), Mouse TNF Alpha ELISA (BMS607-3; Thermo Fisher Scientific), and Mouse Leptin Quantikine ELISA (MOB00; R&D Systems), respectively. All assays were performed according to the manufacturers’ instructions.

#### cDNA synthesis and qPCR

Total RNA was extracted from frozen tissue using TRIzol reagent (Invitrogen, Carlsbad, CA) according to the manufacturer’s instructions. cDNA was synthesized using a mix of MgCl2 (2.5 mM), dNTPs (0.5 mM), random primers (17 ng/μL), RNase OUT ribonuclease inhibitor (33.3 U/mL), and M-MLV reverse transcriptase (13.3 U/mL) in 5× First Strand Buffer. Real-time PCR was performed using the Luminaris Color HiGreen qPCR Master Mix Kit (ThermoFisher Scientific, USA) and QuantStudio V.7 Flex Real Time PCR Systems (Applied Biosystems) in a total reaction volume of 10 μL. Cycling conditions included an initial denaturation at 95ºC for 10 minutes followed by 40 cycles at 95ºC for 15 seconds and 60ºC for 1 minute, with a holding stage of 95ºC for 15 seconds, 60ºC for 1 minute and 95 ºC for 15 seconds. All reactions were performed in triplicate. Gene expression was normalized relative to the housekeeping gene GAPDH (muscle/adipose) or HPRTs (hypothalamus) and results are expressed as fold change to the control using the 2−ΔΔCt. All primer sequences are shown in **Table S1**.

#### Western Blot Analysis

Proteins were extracted from frozen tissues and were lysed with RIPA. Samples were homogenized in the Tissue Lyser II (Qiagen) at 30 Hz for 3 minutes. Lysates were centrifuged at 7260 *g* for 15 minutes at 4 °C, and protein concentration was measured using the BCA assay. Protein samples were separated by SDS-PAGE in 8%-12% acrylamide gels using a Mini-PROTEAN Tetra Cell electrophoresis system (Bio-Rad Laboratories, CA, USA) and blotted onto polyvinylidene difluoride (PVDF) membranes (BioRad) using a Bio-Rad Trans-blot SD Semi-dry Transfer Cell (Bio-Rad Laboratories, CA, USA). Membranes were blocked with 5% BSA in TBS-Tween 0,2% for 2 h at room temperature and incubated with the primary antibodies listed **Table S2** overnight at 4 ºC. Membranes were washed with TBS-Tween 0,2% for 5 min 4 times and incubated with the appropriate horseradish peroxidase-conjugated secondary antibodies (1:5000) for 1h at room temperature. After washing the membranes 4 times to remove excess secondary antibody, the Pierce ECL Western chemiluminescent substrate (Thermo Fisher Scientific, MA, USA) was applied. The chemiluminescent signals were detected by exposing the membranes to photosensitive films (FUJI Medical X-Ray Film), which were developed in a Curix 60 processor (AGFA Healthcare). The films were digitized and band intensities were quantified by densitometric analysis with ImageJ (http://rsbweb.nih.gov/ij). Protein levels were expressed in relation to GAPDH (for muscle) and vinculin (for WAT) protein levels. Phosphorylated proteins were normalized to their respective total protein levels.

#### Histology

Paraffin-embedded samples were deparaffinized and rehydrated in xylene and stepwise reductions in alcohol concentrations. H&E staining was performed according to standard histopathological techniques. Images were acquired from 3-4 random fields per sample using a light microscope (Olympus IX73). Adipocyte area was quantified using ImageJ software, with 100 adipocytes analyzed per animal.

#### Sample size

The number of animals was determined before the start of the study using an a priori power analysis performed with G*Power (version 3.1). The analysis was based on a one-way ANOVA with three experimental groups ($\alpha = 0.05$; power = 80%). Expected effect sizes were derived from previous experiments performed in our laboratory using the LLC cachexia model. Body weight, fat mass, skeletal muscle mass and grip strength were considered relevant biological outcomes for determining the required sample size. Ten animals per group were included to provide sufficient statistical power for the planned analyses, while allowing for potential attrition associated with tumor-bearing animals and adhering to the ARRIVE 2.0 recommendations and the 3Rs principle of Reduction.

#### Statistical Analysis

Data are presented as mean ± SEM. The number of animals included in each analysis is indicated as “*n*” in the corresponding figure legend. Mice were randomly assigned to experimental groups while ensuring comparable initial body weights across groups, and all animals were handled similarly throughout the study. Mice were individually identified by ear marking and housed in labeled cages according to their experimental group. To minimize potential confounding factors, all animals were maintained under identical housing conditions, and treatments were administered at the same time of day. Cage positions remained fixed throughout the experiment. Blinding was employed for certain measurements performed in the study (e.g., histology, grip strength test). Animals or samples were excluded from the analysis if the values evidenced experimental failure and deviated by more than two standard deviations from the group mean.

Statistical analyses were performed using GraphPad Prism 10 (GraphPad Software). Comparisons between two groups were conducted using an unpaired two-tailed Student’s *t*-test. Multiple groups were analyzed by one-way ANOVA, followed by Tukey’s test. Tumor volume over time was analyzed using a two-way repeated-measures (RM) ANOVA with time and treatment as factors. followed by Sidak’s post hoc test. Analysis of covariance (ANCOVA) was used to analyse fat mass, gonadal white adipose tissue mass, and gastrocnemius muscle mass, with tumor mass included as a covariate.

Statistical significance was defined as $p < 0.05$.

#### Supplementary References


1 Anfray C, Mainini F, Digifico E. Intratumoral combination therapy with poly(I:C) and resiquimod synergistically triggers tumorassociated macrophages for effective

systemic antitumoral immunity. *J Immunother Cancer*. 2021;9. doi:10.1136/jitc2021002408

2 Germano G, Frapolli R, Belgiovine C, *et al.* Role of macrophage targeting in the antitumor activity of trabectedin. *Cancer Cell*. 2013;23:249–62. doi: 10.1016/j.ccr.2013.01.008
